# T-type Calcium Channel Enhancer SAK3 Induces Oxidative and Nucleolar Stress in MCF7 Breast Cancer Cells

**DOI:** 10.64898/2026.12.21.775693

**Authors:** Ghazala Rahman, Yashashwini Subbamanda Dinesh, Tharunika Subramanian, Satabdi Deka, Andres D Maturana, Anamika Bhargava

## Abstract

T-type voltage-gated calcium channels (TTCCs) have emerged as promising targets in breast cancer therapy due to their involvement in calcium-mediated regulation of cell growth, apoptosis, and stress responses. Among TTCC isoforms, Ca_V_3.1 is downregulated in luminal breast cancer, suggesting a tumor-suppressive function. While previous studies focused on downregulation or inhibition, the therapeutic potential of pharmacologically enhancing TTCC activity remains unexplored. In this study, we investigated the effect of SAK3, a small-molecule enhancer of TTCC isoforms Ca_V_3.1 and Ca_V_3.3, on MCF7 luminal breast cancer cell line. SAK3 treatment at Ca_V_3.1 relevant concentration showed a biphasic response. SAK3 perfusion increased intracellular calcium ([Ca^2+^]_i_) while 24 h treatment significantly reduced ([Ca^2+^]_i_ and cell proliferation, accompanied by increased nucleolar stress and reactive oxygen species (ROS). Interestingly, cAMP Response Element-Binding protein (CREB) phosphorylation remained unaffected, suggesting involvement of alternative compensatory pathways. This is the first study to report the anti-proliferative potential of TTCC isoform-specific enhancement in breast cancer. Further investigation using patient-derived organoids or xenograft models could validate the therapeutic promise of TTCC enhancers *in vivo*.

## 1. Introduction

Breast cancer is one of the most prevalent and aggressive cancers in the world, and has a tremendous impact on public health due to its high incidence and mortality rates [1]. Novel therapeutic strategies are urgently needed, as conventional treatments like chemotherapy and targeted therapies often face limitations such as resistance and off-target effects [2]. Intracellular calcium ([Ca^2+^]_i_) signaling has a critical role in controlling several important biological functions, such as gene expression [3], apoptosis [4], and cell proliferation [5]. Dysregulation of Ca^2+^ homeostasis is implicated in several diseases [6–9], including cancer [10], where it supports abnormal cell growth and survival. As a result, manipulating Ca^2+^ signaling pathways present an attractive approach for suppressing tumor growth.

T-type voltage-gated calcium channels (TTCCs) have emerged as important regulators in cancer due to the central role of Ca²⁺ in cancer development [11]. TTCC window current due to their activation at near membrane potential, allows entry of Ca^2+^ inside the cells even in non-excitable cells. The three TTCC isoforms, Ca_V_3.1, Ca_V_3.2, and Ca_V_3.3, are encoded by three genes, *CACNA1G*, *CACNA1H*, and *CACNA1I* respectively. Ca_V_3.1 acts as a tumor suppressor and is downregulated in luminal breast cancer while Ca_V_3.2 has a potential role in tumor proliferation [12,13]. The role of Ca_V_3.3 in breast cancer remains underexplored and inconclusive with only one report stating its tumor proliferative function [14]. The potential roles of TTCC isoforms are studied either by siRNA mediated downregulation [15] or overexpression of channels [12]. There are no studies so far that have stimulated the activity of Ca_V_3.1 channel (since evidence suggests its tumour suppressor action) to observe its potential therapeutic effect in luminal breast cancer.

In this study, we provide evidence for the first time that enhancing TTCCs in isoform specific manner may be beneficial in luminal breast cancer. We demonstrated this using SAK3, a small molecule enhancer of TTCCs. It is specifically known to increase Ca_V_3.1 and Ca_V_3.3 Ca^2+^ currents at low concentrations [16]. We show that treatment of SAK3 decreased cytosolic Ca^2+^ levels in MCF7 luminal breast cancer cells, along with a reduction in the cell proliferation. This reduction in proliferation was accompanied by an increase in reactive oxygen species (ROS) and nucleolar stress. Notably, cAMP Response Element-Binding protein (CREB) phosphorylation was not altered by SAK3 treatment. We speculate that SAK3 may exert its anti-proliferative effects through calcium-mediated induction of oxidative and nucleolar stress, independent of the CREB signaling pathway.

By revealing how SAK3-mediated enhancement of TTCCs alters cellular stress and Ca²⁺ dynamics in luminal breast cancer cells, these findings introduce a new concept in which isoform-specific enhancement of TTCCs (since SAK3 is selective to Ca_V_3.1 and Ca_V_3.3 only) may offer a promising alternative to the existing inhibitory strategies for breast cancer therapeutics.

## 2. Results and Discussion

### 2.1. TTCC enhancement by SAK3 triggered biphasic calcium response and reduced proliferation in luminal breast cancer cells

In our previous studies, we observed differential expression of TTCC isoforms across various breast cancer subtypes [13]. Specifically, Ca_V_3.1 was consistently downregulated across all subtypes. Based on this, we hypothesized that enhancing Ca_V_3.1 activity could provide therapeutic benefit.

We first experimentally determined the expression of TTCC isoforms in MCF7 cells. We observed expression of all three isoforms *CACNA1G*, *CACNA1H,* and *CACNA1I* albeit at differential levels (Fig 1A). Ca_V_3.2 had the highest expression, followed by Ca_V_3.3 while Ca_V_3.1 remained at minimal levels in MCF7 cells. Our results are in agreement with previously published data [17,18] and with data from online patient repositories where Ca_V_3.1 expression is downregulated in breast cancer patients [13] as opposed to other isoforms. Given that Ca_V_3.1 is downregulated in MCF7 cells, while Ca_V_3.2 and Ca_V_3.3 are upregulated, the therapeutic effects of TTCC enhancement if any, are likely to be mediated through Ca_V_3.1.

**Figure 1:**
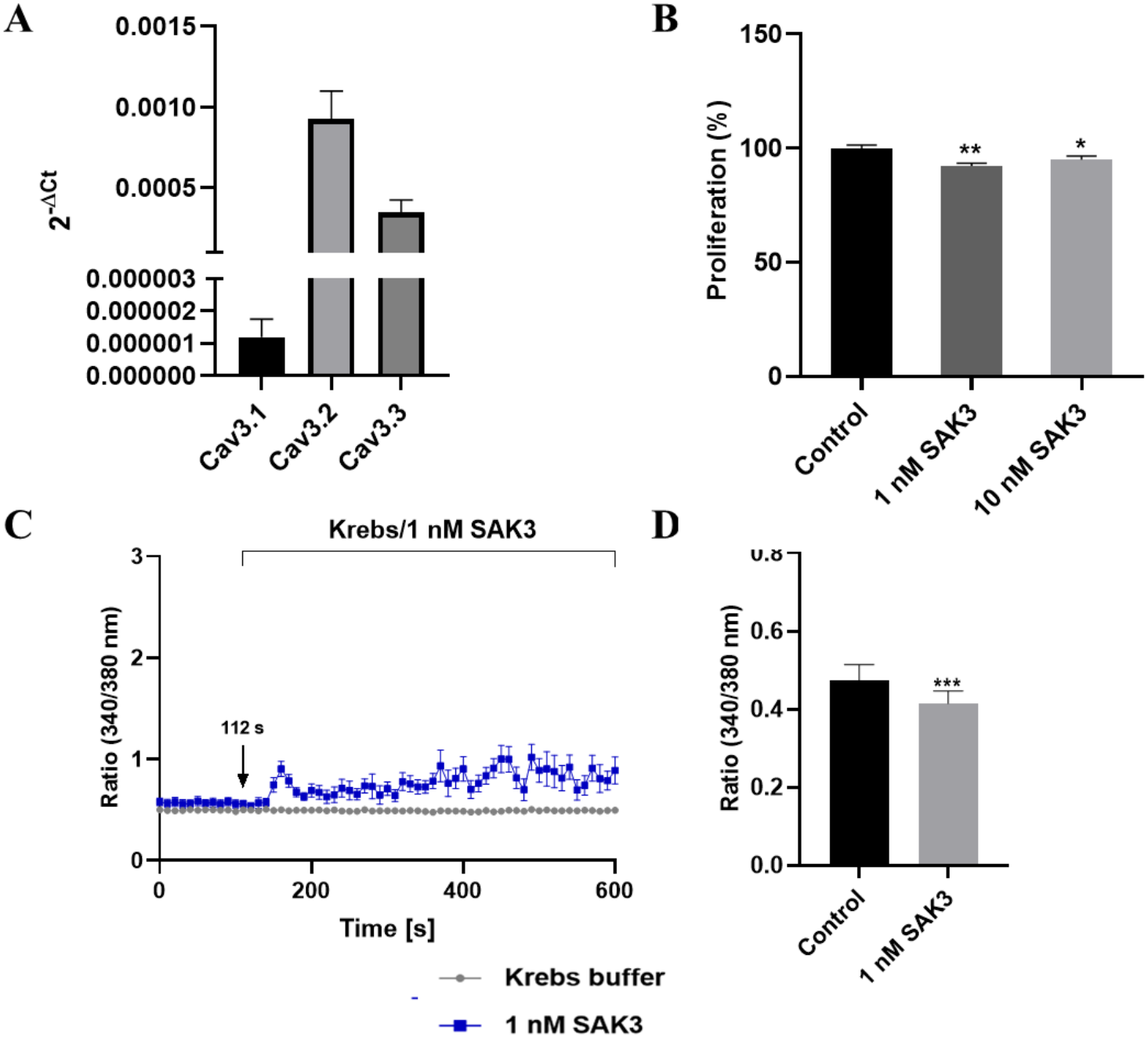
Basal TTCC isoform expression and SAK3-induced changes in proliferation and [Ca^2+^]_i_ in MCF7 cells. (A) Graph represents basal TTCC (Ca_V_3.1, Ca_V_3.2, and Ca_V_3.3) expression measured by qPCR in MCF7 from 4-6 biological replicates. (B) SAK3 treatment significantly inhibited MCF7 cell proliferation. The experiment was conducted in three biological replicates, with 36–48 wells analyzed per sample. (C) Perfusion of SAK3 led to an increase in [Ca^2+^]_i_. Three biological replicates were performed and the number of cells analysed is more than 15. (D) [Ca^2+^]_i_ was recorded for 5 seconds and averaged, showing a reduction in [Ca^2+^]_i_ following 24 h SAK3 treatment. *p ≤ 0.05, **p≤ 0.001, and ***p ≤ 0.0001.

Since SAK3 is known to enhance the activity of Ca_V_3.1 [16] which has a potential tumor suppressive role [12], we wanted to check its effect in luminal breast cancer cell line, MCF7. As previously described by Yabuki et al., [16] we initially used 1-10 nM SAK3 concentration range that showed selective Ca_V_3.1 channel enhancement. Methyl Thiazolyl Tetrazolium (MTT) assay showed that 1 and 10 nM SAK3 significantly decreased MCF7 cell proliferation (Fig 1B). This was according to the hypothesis that enhancing the activity of tumor suppressor gene Ca_V_3.1 could decrease the proliferative potential of the cells. Though the effect is less pronounced but still significant. We further speculated that SAK3 might disrupt Ca²⁺ homeostasis by increasing Ca^2+^ influx in MCF7 cells leading to apoptosis and thus reduced proliferation. This prompted us to investigate the effect of SAK3 on the [Ca^2+^]_i_ in MCF7 cells.

We used 1 nM SAK3 as it demonstrated the most significant impact on the proliferation of MCF7 cells (Fig 1B). [Ca^2+^]_i_ in MCF7 cells was measured immediately after SAK3 perfusion as well as after 24 h of treatment. Consistent with the mode of action of SAK3, perfusion with 1 nM SAK3 rapidly increased [Ca^2+^]_i_ (Fig 1C). However, 24 h SAK3 treatment significantly reduced [Ca^2+^]_i_ indicating a biphasic homeostatic response (Fig 1D). Our findings suggest that initial TTCC enhancement by SAK3 may trigger feedback inhibition, internalization, or altered expression, ultimately dampening [Ca^2+^]_i_ levels. Such regulation of TTCCs has been previously reported [19]. This dynamic regulation likely reflects a homeostatic mechanism to prevent Ca²⁺ overload and maintain cellular equilibrium.

### 2.2. SAK3 mediated [Ca^2+^]i reduction induced nucleolar stress in MCF7 cells

Since reduced [Ca^2+^]_i_ level is known to impair rRNA synthesis and induce nucleolar stress [20], we performed Thioflavin T (ThT) assay to observe nucleolar stress upon 24 h SAK3 treatment. SAK3-treated MCF7 cells showed significantly reduced nucleolar puncta (18 % decrease) compared to controls (Fig 2), indicating nucleolar stress. Under normal conditions, nucleolar proteins form distinct punctate structures, but stress disrupts nucleolar integrity. Here nucleolar stress likely resulted from SAK3-induced Ca²⁺ reduction, as Ca²⁺ is essential for RNA polymerase I activity [21].

**Figure 2:**
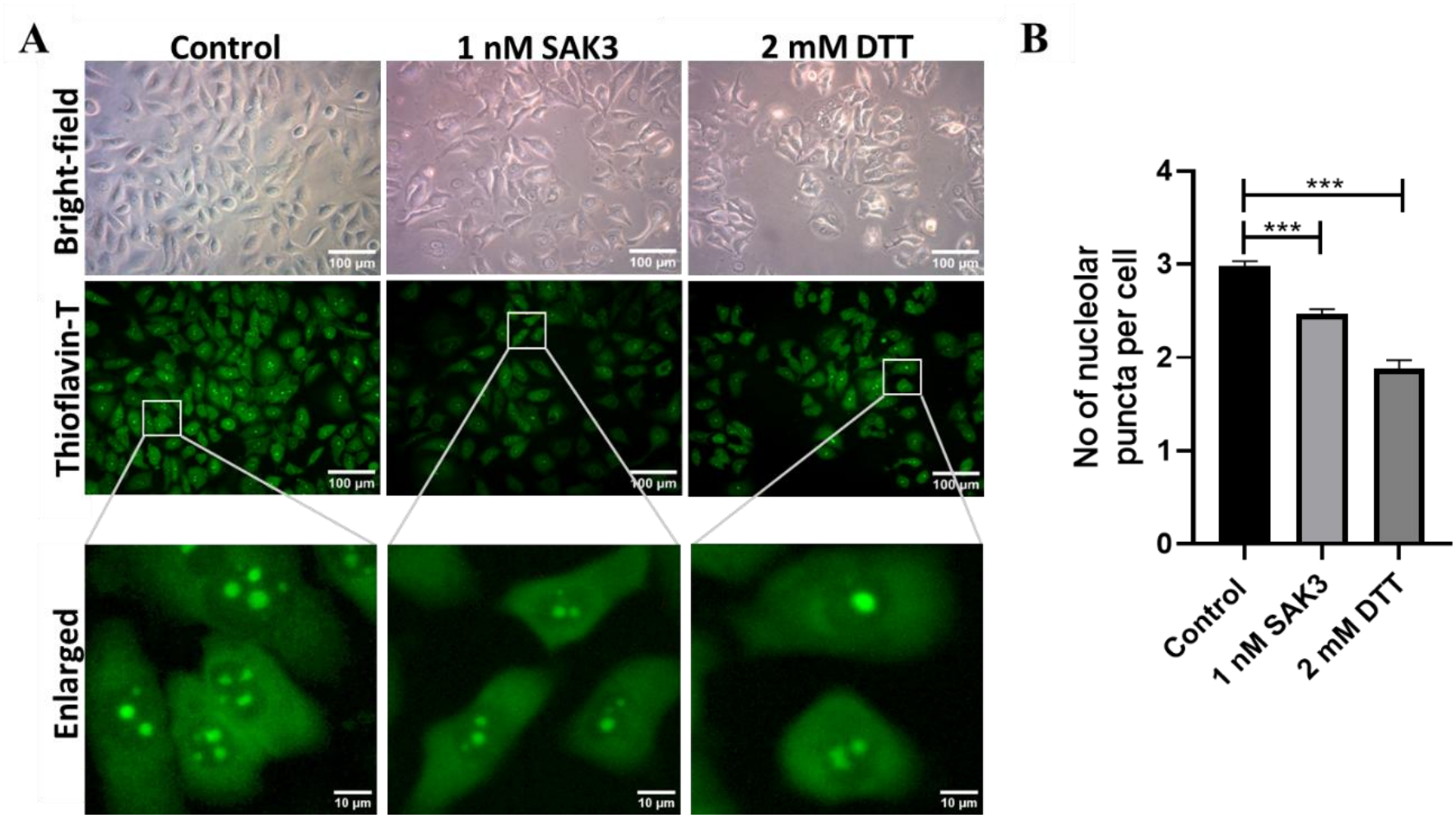
SAK3 induced nucleolar stress in MCF7 cells. (A) Representative images of punctate nucleolar pattern in control, SAK3 treated and DTT (positive control) treated cells. Images were taken at 20 X magnification. Scale denotes 100 μm in the first two rows and 10 μm in the last row (enlarged) images. (B) Graph represents number of nucleolar puncta per cell in all the experimental groups. All data are plotted as mean ± SEM from n = 322-573 cells. Dunn’s multiple comparisons test was used to analyse the data. *** denotes p ≤ 0.0001.

### 2.3 SAK3 elevated intracellular ROS in MCF7 cells

Dysregulation of [Ca^2+^]_i_ and nucleolar stress are known to generate ROS within the cell [22,23]. We performed 2’7’ -Dichlorodihydrofluorescein diacetate (DCFDA) assay to access ROS generation upon SAK3 treatment. Our results showed that 24 h SAK3 treatment significantly increased (3.9-fold) ROS levels in MCF7 cells (Fig 3). Increased ROS may originate from, and in turn promote, Ca²⁺ dysregulation and nucleolar stress indicating their reciprocal relationship [24–26]. Both Ca²⁺ overload and depletion can trigger ROS through different pathways [27], though the exact mechanism needs further investigation.

**Figure 3:**
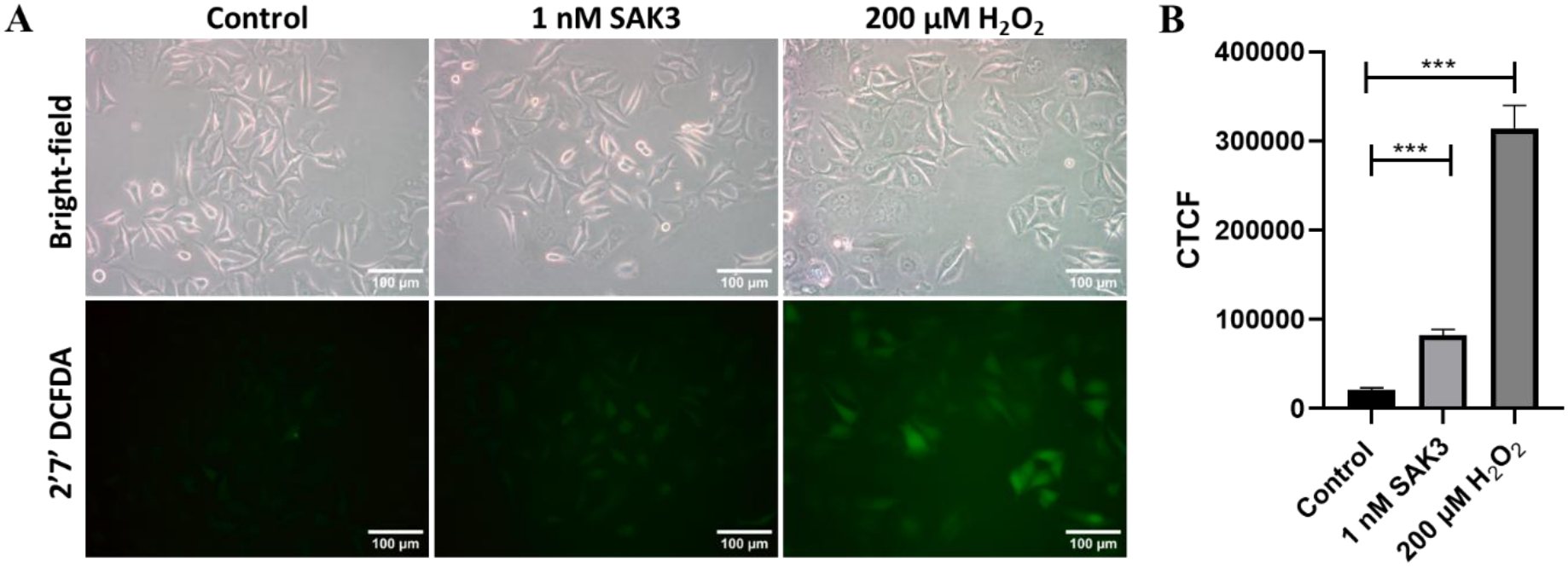
SAK3 induced ROS generation in MCF7 cells. (A) Representative images of control, SAK3 treated and H_2_O_2_ (positive control) treated cells. Images are taken at 20X magnification. Scale denotes 100 μm. (B) Graph represents observed ROS per cell in terms of CTCF. All data are plotted as mean ± SEM from n = 99-101 cells in all groups. Dunn’s multiple comparisons test was used to analyse the data. *** denotes p ≤ 0.0001.

### 2.4. CREB-phosphorylation was unaltered upon SAK3 treatment in MCF7 cells

In order to further understand the downstream mechanism, we observed the activity of CREB. Elevated [Ca^2+^]_i_ activates Ca²⁺/calmodulin-dependent kinases, which phosphorylate CREB, enabling transcriptional activation of downstream genes [28]. CREB is a transcription factor critical for proliferation, survival, and differentiation. Since SAK3 affects [Ca^2+^]_i_, we used a cAMP Response Element (CRE)-luciferase reporter system to assess CREB activity upon SAK3 treatment. Phosphorylated CREB binds to CRE elements to drive downstream luciferase expression, and the expressed luciferase enzyme generates bioluminescence upon substrate oxidation, providing a direct readout of CREB activity. Based on the reduced [Ca^2+^]_i_ (Fig 1C), we expected a decreased CREB phosphorylation and transcription. Notably, SAK3 treatment did not alter CREB phosphorylation (Fig 4), indicating that CREB-mediated transcription remained largely unaffected possibly due to compensatory activation of CREB through alternative signaling pathways such as Protein Kinase A (PKA) or Mitogen activated protein kinase (MAPK)/Extracellular signal regulated kinase (ERK). In contrast, previous studies in hippocampal neurons reported SAK3-induced CREB activation and neurogenesis [29], suggesting that these effects are likely cell-type specific.

**Figure 4:**
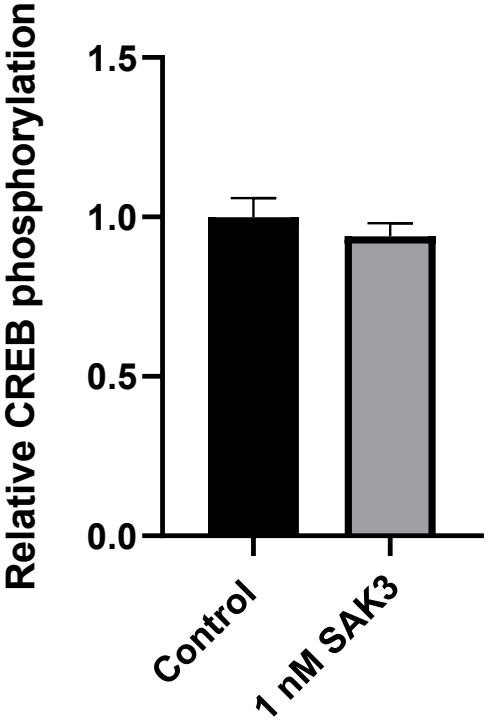
SAK3 treatment did not alter CREB phosphorylation in MCF7 cells. The graph represents the relative levels of phosphorylated CREB with or without 1 nM SAK3 treatment. All data are plotted as mean ± SEM from two biological replicates with a total of n=10 wells per group. One sample t-Test was performed to analyse the fold change.

## 3. Conclusion and limitation

Our study provides novel insight into the unexplored role of TTCC enhancement in breast cancer. We showed that SAK3 mediated enhancement of TTCC activity caused Ca²⁺ imbalance in MCF7 cells, resulting in reduced cell growth, nucleolar stress, and increased ROS level. We speculate that this could be due to the specific effect of SAK3 on Ca_V_3.1 isoform since at the SAK3 concentration used in our study, it does not affect Ca_V_3.2 isoform. Also, since Ca_V_3.3 expression is already higher in luminal breast cancer, it is unlikely that SAK3 effect on Ca_V_3.3 will be therapeutic. Therefore, it is likely that the antiproliferative effects seen in our study are due to the SAK3 action on Ca_V_3.1 isoform. Although the effect of SAK3 on proliferation is limited but still significant. With these results, we challenge the traditional view that only Ca²⁺ overload is responsible for inhibiting cancer cell proliferation. Importantly, the maintenance of CREB activity despite altered Ca²⁺ dynamics also suggests compensatory mechanisms. While our study is restricted to [Ca^2+^]_i_ measurements, differential effects of SAK3 on endoplasmic reticulum or mitochondrial Ca²⁺ could underlie the observed oxidative and nucleolar stress. Future isoform-specific and prolonged treatment studies will be essential to elucidate the precise molecular mechanisms involved. Such insights could refine the therapeutic potential of TTCC enhancers and guide precision targeting in breast cancer subtypes. Nonetheless our findings lay the groundwork for future research into TTCC enhancement as a promising therapeutic approach.

## 4. Materials and Methods

### 4.1 Cell culture and proliferation assay

MCF7 luminal type breast cancer cells were obtained from NCCS, Pune, India and maintained under standard cell culture conditions. Cells were seeded in 24-well plates, treated with SAK3, and cell proliferation was assessed by MTT assay after 72 h as described previously [13].

### 4.2 Quantitative PCR experiments

Quantitative PCR (qPCR) was done using QuantStudio 3 Real-Time PCR system (Applied Biosystems), as reported previously [13]. Primers used are given in Table 1.

### 4.3 Intracellular calcium imaging

MCF7 cells were seeded on poly-D-lysine coated coverslips. After 24h, 1 nM SAK3 was added (concentration determined from proliferation experiments). Following 24 h SAK3 treatment, cells were loaded with 5 µM Fura-2,AM (F1221, Invitrogen) for 30 min. Fluorescence imaging assessed [Ca^2+^]_i_ at rest. For acute effects, cells were loaded with Fura-2,AM and perfused with 1 nM SAK3 in time-lapse mode using Patch Master ^TM^ software. The ratio of 510 nm emission upon excitation at 340 nm and 380 nm was used to determine [Ca^2+^]_i_.

### 4.4 Thioflavin T assay for cellular stress

MCF7 cells were seeded on poly-D-lysine coated coverslips and serum-starved for 24 h for synchronizing the cell cycle. Following starvation, cells were treated with 1 nM SAK3 in complete DMEM for 24 h. Cells treated with 2 mM dithiothreitol (DTT) served as positive controls, as DTT dysregulates ribosome biosynthesis crucial for nucleolar health [30]. Post-treatment, cells were washed with 1 X PBS and incubated with 1 μg/mL Hoechst in DMEM for 15 minutes at 37°C. Subsequently, 10 μM ThT in 1 X PBS was added for 10 minutes at 37°C. After staining, cells were washed with Krebs HEPES buffer (11.5 mM HEPES, 120 mM NaCl, 6 mM KCl, 1.8 mM CaCl2, 1.2 mM MgCl2, 10 mM D-Glucose pH-7.4) and imaged using Olympus 1X73 fluorescence microscope. Nucleolar stress was evaluated by manually counting punctate structures in nucleolar regions per cell using ImageJ, where reduced puncta indicates nucleolar stress [31].

### 4.5 2’7’ -Dichlorodihydrofluorescein diacetate assay for reactive oxygen species measurements

To evaluate if SAK3 treatment altered ROS in MCF7 cells, DCFDA assay was performed on SAK3-treated MCF7 cells. Cells were seeded on poly-D-lysine coated coverslips, serum-starved for 24 h, then treated with 1 nM SAK3 for 24 h. Post-treatment, cells were incubated with DCFDA (D6883, Sigma) in DMEM for 45 minutes at 37°C, washed with 1 X PBS, and imaged using Olympus 1X73 fluorescence microscope. Corrected total cell fluorescence (CTCF) was measured to calculate ROS levels. Hydrogen peroxide (200 μM) served as the positive control [32].

### 4.6 Luciferase assay for CREB phosphorylation

MCF7 cells were seeded in 24-well plates. 24 h after seeding, cells were transfected with pCRE-Luc and pRL plasmids (9:1 ratio, 1 μg total/well) using PEI MAX (24765, Polysciences) according to manufacturer’s protocol. pCRE-Luc contains two copies of CRE elements (Gene Bank: AF053461, Clontech) to report CREB activity, while pRL (E2231, Promega) encodes Renilla luciferase for normalization. Both plasmids were kindly provided by Dr. Andres Maturana, Nagoya University, Japan. The pfx-H2B-mCherry plasmid (Addgene 175841) served as a transfection control. Following 24 h of 1 nM SAK3 treatment of transfected cells, a luciferase assay was performed using the Dual-Luciferase® Reporter Assay System (Promega E1910) as described previously [33] but adapted to a 96-well plate format. The ENSPIRE multimode plate reader (PerkinElmer EnSpire, Thermoscientific) was used to measure the bioluminescence. The ratio of Firefly to Renilla luciferase bioluminescence was calculated to normalize relative signal. Because phosphorylated CREB binds to CRE elements to drive Firefly luciferase expression, this readout provides a direct quantitative measure of CREB phosphorylation and therefore CREB activity.

### 4.7 Statistical analysis

All the statistics were performed using the GraphPad Prism software version 8.0. All data are presented as mean ± SEM for the given number of experiments. * denotes p ≤ 0.05, ** denotes p ≤ 0.001 and *** denotes p ≤ 0.0001.

## Author contribution: CRediT

**GR:** Methodology, Investigation, Visualization, Formal analysis, Validation, Writing - Original Draft; **YSD**: Methodology, Investigation, Visualization, Validation, Formal analysis, **TS:** Investigation, Validation, Visualization, Formal analysis; **SD:** Investigation, Validation, Visualization, Formal analysis; **ADM**: Conceptualization, Resources, Funding acquisition, Supervision; **AB:** Conceptualization, Methodology, Resources, Supervision, Project administration, Funding acquisition.

## Acknowledgements

GR acknowledge Ministry of Education, YSD and SD thanks CSIR, India for their fellowships.

